# Water-based hypotonic lysis as a detergent-free alternative to freeze–thaw lysis for recombinant adeno-associated virus recovery

**DOI:** 10.64898/2026.12.18.775361

**Authors:** Ronald Smithwick, Andrew Shuler, Sujit Pujhari

## Abstract

Recombinant adeno-associated virus (rAAV) vectors are widely used for gene delivery, yet the complexity of vector production and downstream processing continues to limit their accessibility. Conventional freeze–thaw (FT) lysis is commonly used for intracellular vector recovery but requires repeated temperature cycling. Here, we evaluated water-based hypotonic lysis (WH) as a detergent-free alternative to FT lysis for rAAV recovery. Using rAAV6 as a model, we examined producer cell morphology, vector genome concentrations, capsid protein profiles, and *in vitro* transduction. Hypotonic exposure induced cellular swelling, rounding, and detachment, followed by extensive cellular disruption upon mechanical agitation. Both recovery methods exhibited similar temporal patterns of rAAV6 vector genome concentrations and electrophoretic profiles, with three prominent protein bands corresponding to the expected molecular weights of VP1, VP2, and VP3. rAAV6 preparations recovered by either method mediated green fluorescent protein expression in HEK293T, Huh7.5, and COS-1 cells, whereas Vero cells showed minimal expression. Comparative analysis of six additional capsid types (AAV1, AAV2, AAV4, AAV5, AAV8, and AAV9) showed no statistically significant differences in vector genome concentrations between recovery methods after correcting for multiple comparisons. Collectively, these findings support the feasibility of water-based hypotonic lysis as a detergent-free approach for rAAV recovery that eliminates repeated freeze–thaw cycling while retaining rAAV6-mediated transgene expression. Further quantitative evaluation is warranted to establish total vector recovery, purity, and functional potency across capsid types.

## 1. Introduction

Recombinant adeno-associated virus (rAAV) vectors have emerged as a leading platform for *in vivo* gene delivery, with multiple approved gene therapies and expanding clinical applications (Wang et al., 2019; Byrne et al., 2025, Sorroza-Martinez et al., 2025). Despite these advances, manufacturing complexity, variability in vector yield, and downstream processing costs remain significant challenges (Lyle et al., 2024; Park et al., 2025). Depending on capsid type and production platform, a substantial proportion of rAAV particles may remain associated with producer cells, requiring cell disruption for recovery (Lock et al., 2010; Vandenberghe et al., 2010).

Conventional approaches to cell disruption include repeated freeze–thaw cycles, sonication, and detergent-based lysis (Grieger et al., 2006; Blessing et al., 2018; Ming et al., 2025). Although widely used in research laboratories, repeated freeze–thaw cycles increase sample handling and processing time and may compromise vector integrity and biological activity (Howard and Harvey, 2017; Xu et al., 2022). Detergent-based approaches may introduce residual surfactants requiring additional downstream clearance and monitoring (Islam et al., 2025; Ming et al., 2025). These limitations highlight the need for simpler approaches to rAAV recovery.

Hypotonic lysis exploits the osmotic imbalance between intracellular and extracellular environments, resulting in water influx, cellular swelling, and increased susceptibility to membrane disruption (Pasantes-Morales et al., 2006; Hoffmann et al., 2009). This biophysical principle provides a rationale for investigating water-based hypotonic lysis as a detergent-free approach to recovering cell-associated rAAV particles without repeated freeze–thaw cycling.

In this study, we evaluated water-based hypotonic lysis (WH) as an alternative to conventional freeze–thaw lysis (FT) for rAAV recovery from HEK293T cells. Using rAAV6 as a model, we compared vector genome concentrations, capsid protein profiles, and transgene expression in multiple recipient cell lines. We also extended our comparison to six additional AAV capsid types to assess WH’s broader applicability for laboratory-scale rAAV recovery.

## Materials and Methods

### 2.1 Cell lines and culture reagents

Human embryonic kidney (HEK293T) cells were obtained from ATCC. Human hepatoma (Huh7.5) cells were kindly provided by Dr. Craig E. Cameron (University of North Carolina). African green monkey kidney-derived Vero and COS-1 cells were kindly provided by Dr. Jason L. Rasgon (Pennsylvania State University) and Dr. Michy Kelly (University of Maryland), respectively. All cells were cultured in minimum essential medium (MEM) supplemented with 10% (v/v) fetal calf serum (FCS), 100 U/mL penicillin–100 µg/mL streptomycin (Gibco), and 2 mM L-glutamine (Sigma-Aldrich). Cells were maintained at 37 °C in a humidified 5% CO_2_ atmosphere.

### 2.2 Plasmids

All plasmids used in this study were maintained in the institutional plasmid collection of the Viral Vector Core, University of South Carolina Floyd School of Medicine, Columbia, SC, USA. The AAV packaging plasmids included pXR1, pXR2, pXR4, pXR5, pXR6, pXR8, and pXR9. The adenoviral helper plasmid (pHelper) provided the virus-associated (VA) RNA, E2A, and E4 helper functions. A common AAV transfer plasmid containing a green fluorescent protein (GFP) expression cassette driven by the cytomegalovirus (CMV) promoter and flanked by AAV2 inverted terminal repeats (ITRs) was used across all capsid types.

### 2.3 rAAV production and recovery

HEK293T cells were seeded in T-225 tissue culture flasks one day prior to transfection to reach 80–90% confluency. Cells were transfected using PEI STAR™ transfection reagent (Tocris Bioscience, Cat. #7854; chemically defined polyethylenimine) in a triple-plasmid system comprising a CMV-GFP transfer plasmid, a capsid-specific AAV packaging plasmid, and the adenoviral helper plasmid (pHelper). The relative quantities of the three plasmids were calculated according to their respective molecular sizes to a total of 120 µg DNA per flask. For the CMV-GFP / PXR2 / pHelper combination, plasmid masses were 29.57 µg, 34.93 µg, and 55.50 µg per flask, respectively, corresponding to a mass ratio of approximately 1 : 1.18 : 1.88 (24.6% : 29.1% : 46.3%). Plasmid DNA was complexed with PEI STAR™ at a DNA:PEI mass ratio of 1:3 (w/w) (360 µg PEI per flask) in 5 ml of PBS for 10 min at room temperature before addition to the cells. The culture medium was exchanged at 24 h post-transfection: cells were washed with 1X phosphate-buffered saline (PBS, pH 7.4), and the medium was replaced with virus production medium (VPM) consisting of MEMG supplemented with 5% (v/v) fetal calf serum, 1.5 g/L sodium bicarbonate, 2 mM L-glutamine, 1 mM sodium pyruvate, and 1 g/L glucose (prepared by adding 25 mL fetal calf serum, 10 mL 7.5% NaHCO_3_, 5 mL 200 mM glutamine, 5 mL 100 mM pyruvate, and 2.5 mL 20% glucose to 450 mL MEMG, and equilibrated overnight in a CO_2_ incubator with the cap loosened). At 72 h post-transfection, culture supernatants and producer cells were harvested separately for extracellular and cell-associated vector recovery, respectively.

Culture supernatants were clarified by centrifugation at 2,000 × g for 10 min at 4 °C and filtered through a 0.45-µm PVDF membrane. Extracellular rAAV particles were recovered from the clarified supernatants by polyethylene glycol (PEG 8000) precipitation: a 40% (w/v) PEG stock was added at a 1:4 ratio with 0.5 M NaCl, incubated overnight at 4 °C, and pelleted at 3,000 × g for 30 min at 4 °C.

293T cells were harvested by scraping and pelleted at 300 × g for 5 min at 4 °C. Cell-associated rAAV particles were recovered by either water-based hypotonic lysis (WH) or conventional freeze–thaw lysis (FT), as described in Sections 2.4 and 2.5, respectively; in both workflows, the cell-associated lysate was subsequently combined with the corresponding PEG-precipitated extracellular fraction prior to filtration and purification.

Three independent experiments were conducted to compare water-based hypotonic lysis (WH) and conventional freeze–thaw lysis (FT), with both recovery methods evaluated within each experiment.

### 2.4 Hypotonic lysis method

For water-based hypotonic lysis (WH), HEK293T cell monolayers (72 h post transfection) were washed once with nuclease-free water and incubated with 9 mL of nuclease-free water supplemented with a protease inhibitor cocktail to induce hypotonic lysis. After 10 min, cells were mechanically disrupted by pipetting up and down 10–15 times. Next, 1 mL of 10X phosphate-buffered saline (PBS) was added to restore the buffer concentration. The resulting cell lysates were transferred to 50 mL tubes and sonicated at 30% amplitude for 10 s to shear genomic DNA. Following sonication, the lysates were treated with 10 µL of Dr Nuclease (250 U/mL) at 37 °C for 2 h to degrade residual nucleic acids. The treated cell lysates and PEG-precipitated culture supernatants were centrifuged separately; the clarified cell lysates were then combined with the corresponding PEG-precipitated pellets and passed through a 0.45-μm syringe filter to remove residual cellular debris before rAAV purification.

### 2.5 Conventional freeze–thaw lysis

HEK293T cell monolayers were harvested by scraping and resuspended in 10 mL PBS supplemented with a protease inhibitor cocktail. The cell suspensions were transferred to 50 mL tubes and subjected to three freeze–thaw cycles (15 min thaw and 3 h freeze at −80 °C). After the final cycle, the lysates were sonicated at 30% amplitude for 10 s to disrupt residual intact cells and shear genomic DNA. Following sonication, the lysates were treated with 10 μL of Dr Nuclease (250 U/mL) at 37 °C for 2 h to degrade residual nucleic acids. The treated cell lysates and PEG-precipitated culture supernatants were centrifuged separately; the clarified cell lysates were then combined with the corresponding PEG-precipitated pellets and passed through a 0.45-μm syringe filter to remove residual cellular debris before rAAV purification.

### 2.6 rAAV6 purification and storage

The filtered vector preparations were centrifuged at 45,450 × g for 2 h at 4 °C, and the resulting pellets were resuspended in vector suspension medium (VSM). The vector suspensions were transferred to fresh microcentrifuge tubes and further clarified at 10,000 rpm for 5 minutes at 4 °C in a tabletop centrifuge. The clarified supernatants were aliquoted into sterile microcentrifuge tubes and stored at −80°C until further analysis.

### 2.7 Quantification of vector genomes by quantitative PCR

Vector genome concentrations were determined using a standardized quantitative PCR (qPCR) assay established at the Viral Vector Core, University of South Carolina Floyd School of Medicine. A standard curve was generated using serial dilutions of a commercially obtained AAV reference standard. Amplification was performed using SYBR Green PCR Master Mix (Fisher Scientific, Cat. No. 4309155) and a MyiQ single-color real-time PCR detection system (Bio-Rad Laboratories). Primers targeting the inverted terminal repeat (ITR) region of the AAV genome were used for amplification. The ITR forward primer (5’ GGAACCCCTAGTGATGGAGTT 3’) and the ITR reverse primer (5’ CGGCCTCAGTGAGCGA 3’). Quantification cycle (Cq) values were interpolated against the standard curve to determine vector genome concentrations, expressed as genome copies per milliliter (GC/mL).

### 2.8 SDS-PAGE and Coomassie Brilliant Blue staining

The protein profiles of rAAV preparations obtained using WH and FT lysis were assessed by sodium dodecyl sulfate–polyacrylamide gel electrophoresis (SDS-PAGE) followed by Coomassie Brilliant Blue staining. Equal sample concentrations were mixed with NuPAGE sample buffer containing β-mercaptoethanol and heat-denatured prior to electrophoresis. Following electrophoretic separation, gels were stained with Coomassie Brilliant Blue G-250 and destained to remove excess dye. The stained gels were imaged using an Odyssey infrared imaging system (LI-COR Biosciences). Protein banding patterns were evaluated qualitatively to assess the relative purity of the vector preparations and the presence of the three major AAV capsid proteins, VP1, VP2, and VP3.

### 2.9 Assessment of GFP reporter expression

GFP reporter expression was evaluated in HEK293T, Huh7.5, COS-1, and Vero cells seeded in two-chamber slides at 5 × 10□ cells/well in 1 mL of culture medium per well overnight before transduction. Cells were transduced with WH- or FT-derived rAAV6 preparations at an equivalent vector dose of 1 × 10□ vg/cell in a final volume of 1 mL per well. The inoculum was replaced with fresh medium after 24 h. At 72 h post-transduction, GFP fluorescence was examined using an EVOS fluorescence microscope (Advanced Microscopy Group). Representative fluorescence micrographs from three independent experiments were evaluated qualitatively to compare GFP expression patterns between cells transduced with WH- and FT-derived rAAV6 preparations.

### 2.10 Statistical analysis of the comparative dataset

Statistical analyses were performed using R. Data were log_10_-transformed prior to statistical analysis and are presented as individual observations with geometric means. Comparisons between the WH and FT groups within each capsid type were performed using two-tailed paired Student’s t-tests. The Holm method was applied to adjust for multiple comparisons across the seven capsid types. Effect estimates were expressed as geometric mean ratios (WH/FT) with corresponding unadjusted 95% confidence intervals (CIs). Holm-adjusted p-values < 0.05 were considered statistically significant.

## 3. Results

### 3.1 Water-based hypotonic lysis induces morphological changes and disruption of rAAV6-producing HEK293T cells

Water-based hypotonic lysis exploits the difference in water potential between the intracellular and extracellular environments (Figure 1A). To examine the morphological changes associated with WH, GFP-expressing rAAV6-producing HEK293T cells were visualized by fluorescence microscopy. Before hypotonic exposure, cells showed widespread GFP fluorescence throughout the monolayer (Figure 1B). Hypotonic exposure was associated with pronounced cellular rounding, swelling, and detachment from the culture surface (Figure 1C). Following mechanical disruption, we observed a marked reduction in intact GFP-positive cells (Figure 1D), consistent with extensive cellular disruption.

**Figure 1.**
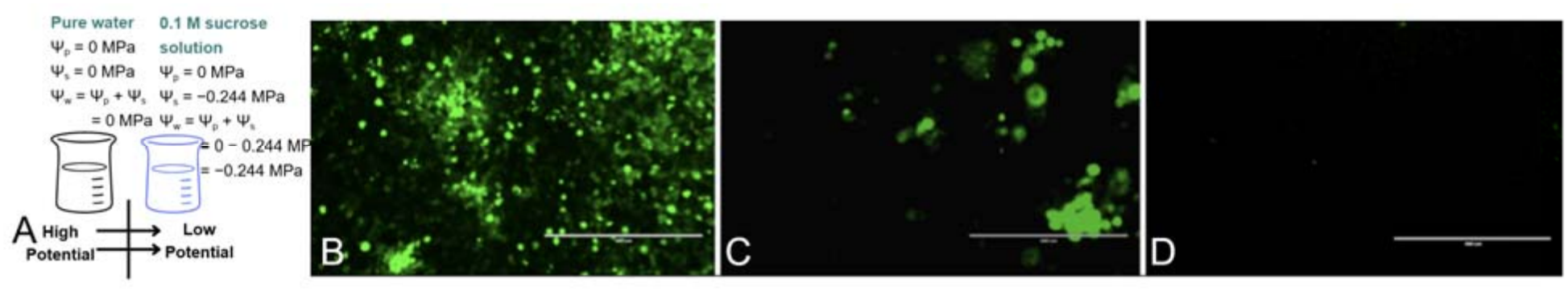
Biophysical principle of water-based hypotonic lysis and associated morphological changes in rAAV6-producing HEK293T cells. (A) Schematic representation of the difference in water potential between pure water and a sucrose solution, illustrating the principle of osmosis. (B–D) Representative fluorescence micrographs of GFP-expressing HEK293T cells at 72 h post-transfection showing (B) intact cells before hypotonic exposure, (C) cellular rounding and swelling following hypotonic exposure, and (D) loss of intact GFP-positive cells following mechanical disruption. Scale bars, 400 μm.

### 3.2 Comparative assessment of vector genome concentrations across multiple AAV capsid types

To extend our observations beyond AAV6, we examined vector genome concentrations across six additional AAV capsid types — AAV1, AAV2, AAV4, AAV5, AAV8, and AAV9 — each carrying a common CMV-GFP reporter cassette (Figure 5). Vector genome concentrations varied both within and across capsid types. Although the magnitude and direction of differences between WH and FT varied by capsid, WH yields were comparable to FT across all capsid types, with no capsid showing a statistically significant reduction after Holm correction for multiple comparisons (adjusted p = 0.073– 0.483). Together, these results indicate that WH recovers vector genomes at levels comparable to, or higher than, FT across diverse AAV capsid types.

### 3.3 Comparative assessment of rAAV6 capsid protein profiles and purity following WH and FT lysis

To assess the protein composition and relative purity of rAAV6 preparations recovered using WH and FT lysis, we analyzed samples by SDS-PAGE followed by Coomassie Brilliant Blue staining. Both preparations exhibited three predominant protein bands corresponding to the expected molecular weights of the major AAV capsid proteins VP1 (∼87 kDa), VP2 (∼72 kDa), and VP3 (∼62 kDa) (Figure 3). Although additional faint protein bands were more apparent in the WH-derived preparation, the overall electrophoretic profiles were similar between the two recovery methods. No additional prominent protein bands were apparent in the WH-derived preparation relative to the FT-derived preparation.

### 3.4 In vitro transduction of human and nonhuman primate cell lines by rAAV6 recovered using WH and FT lysis

To determine whether rAAV6 recovered using WH retained its biological activity, we evaluated GFP reporter expression in HEK293T, Huh7.5, COS-1, and Vero cells at 72 h post-transduction. GFP fluorescence was readily detectable in HEK293T, Huh7.5, and COS-1 cells transduced with rAAV6 preparations obtained using either lysis method (Figure 4). Qualitative examination of fluorescence micrographs revealed more widespread GFP expression in cells transduced with WH-derived rAAV6, particularly in Huh7.5 and COS-1 cells. In contrast, Vero cells showed minimal GFP fluorescence with either preparation. Collectively, these findings demonstrate that rAAV6 recovered using WH retained its ability to mediate transgene expression across multiple recipient cell lines.

## Discussion

Recombinant adeno-associated virus (rAAV) manufacturing has advanced considerably, yet vector recovery and purification remain important challenges for research and clinical applications (Lee and Park, 2026; Park et al., 2025). Increasing demand for rAAV vectors has stimulated interest in approaches that simplify production while maintaining vector quality and biological activity. In this study, we evaluated water-based hypotonic lysis (WH) as a detergent-free alternative to conventional freeze–thaw lysis (FT) for laboratory-scale rAAV recovery.

The distribution of rAAV particles between producer cells and culture supernatants varies considerably across serotypes (Vandenberghe et al., 2010), underscoring the need to consider both cell-associated and extracellular vector populations during recovery. WH exploits the osmotic gradient between intracellular and extracellular environments, promoting water influx, cellular swelling, and increased susceptibility to membrane disruption (Hoffmann et al., 2009). Consistent with this mechanism, HEK293T cells showed pronounced rounding, swelling, and detachment after hypotonic exposure, along with a marked reduction in intact GFP-positive cells after mechanical disruption (Figure 1).

Both recovery methods exhibited similar temporal patterns of rAAV6 vector genome concentrations (Figure 2). However, conventional qPCR-based quantification does not distinguish intact vector genomes from incomplete genomes containing the targeted sequence. Furuta-Hanawa et al. demonstrated that intact vector genome concentrations measured by two-dimensional droplet digital PCR (2D ddPCR) correlated strongly with biological activity under accelerated stability conditions, whereas conventional single-target qPCR measurements showed no such correlation (Furuta-Hanawa et al., 2019). These findings highlight the limitations of relying solely on vector genome concentrations to assess vector functionality and underscore the importance of complementary biochemical and functional characterization (Kontogiannis et al., 2024; Van den Berghe, 2024).

**Figure 2.**
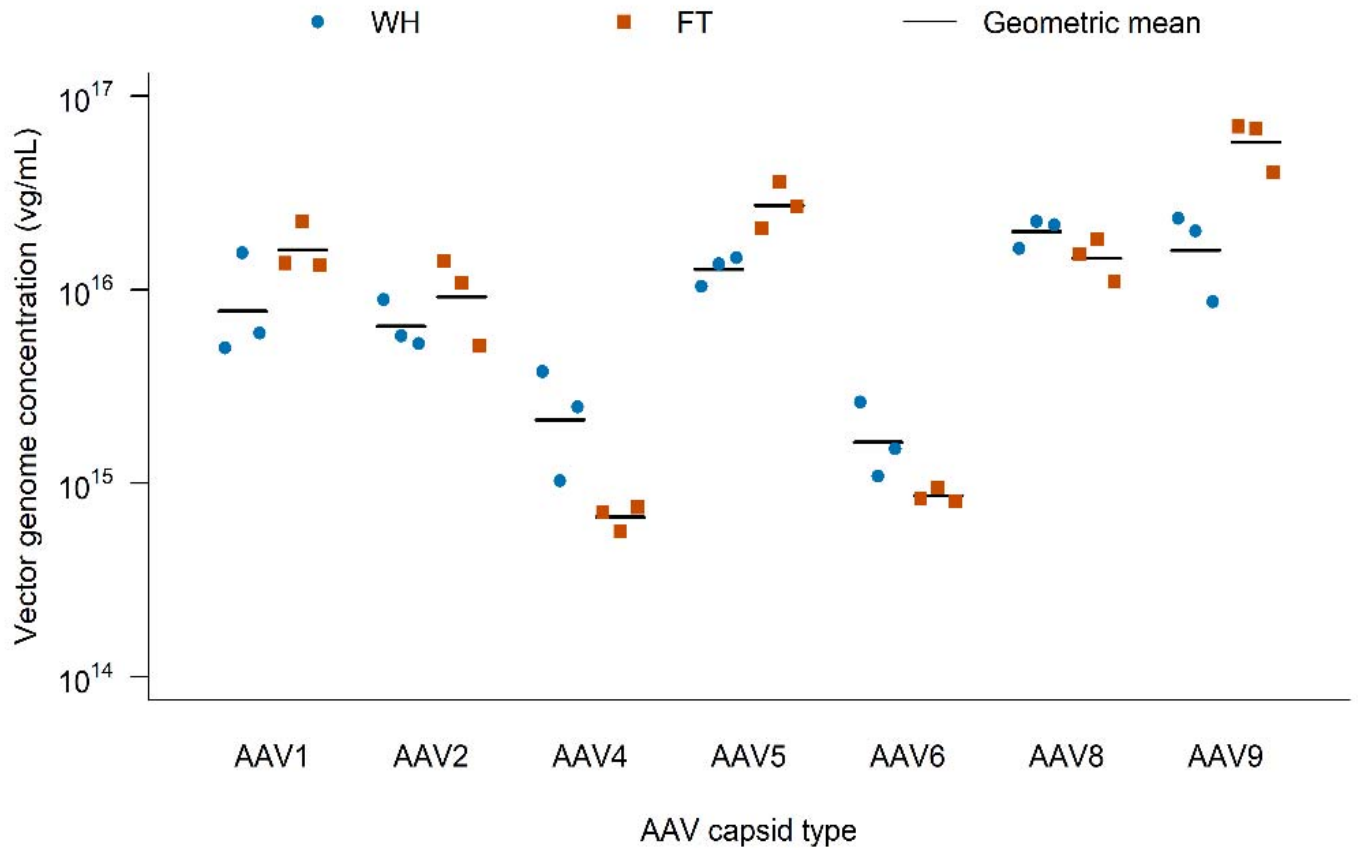
Comparative assessment of vector genome concentrations across seven recombinant AAV capsid types. Vector genome concentrations of recombinant AAV1, AAV2, AAV4, AAV5, AAV6, AAV8, and AAV9 preparations carrying a common CMV-GFP reporter cassette were compared between water-based hypotonic lysis (WH, blue circles) and freeze–thaw lysis (FT, orange squares). Each symbol represents an individual observation (n = 3 per group), and horizontal black lines indicate geometric means. Vector genome concentrations are expressed as vector genomes per milliliter (vg/mL) and displayed on a logarithmic scale.

**Figure 3.**
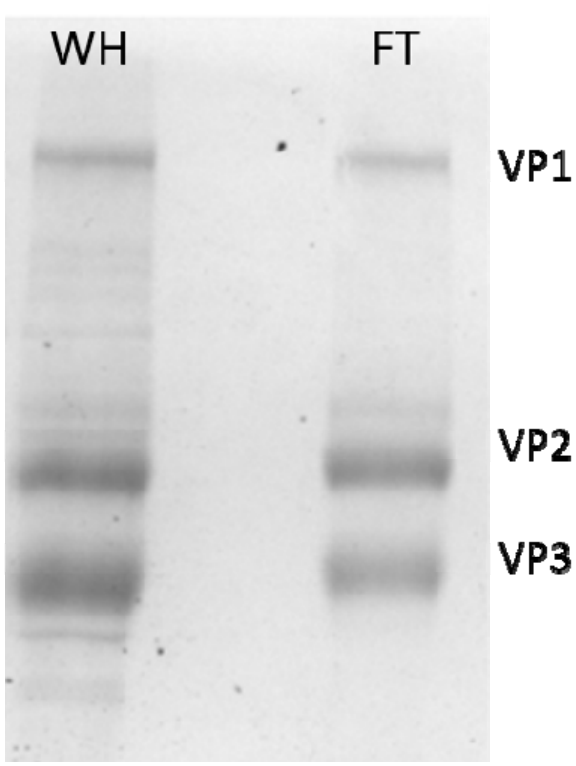
Comparative analysis of rAAV6 capsid protein profiles following water-based hypotonic and freeze–thaw lysis.

**Figure 4.**
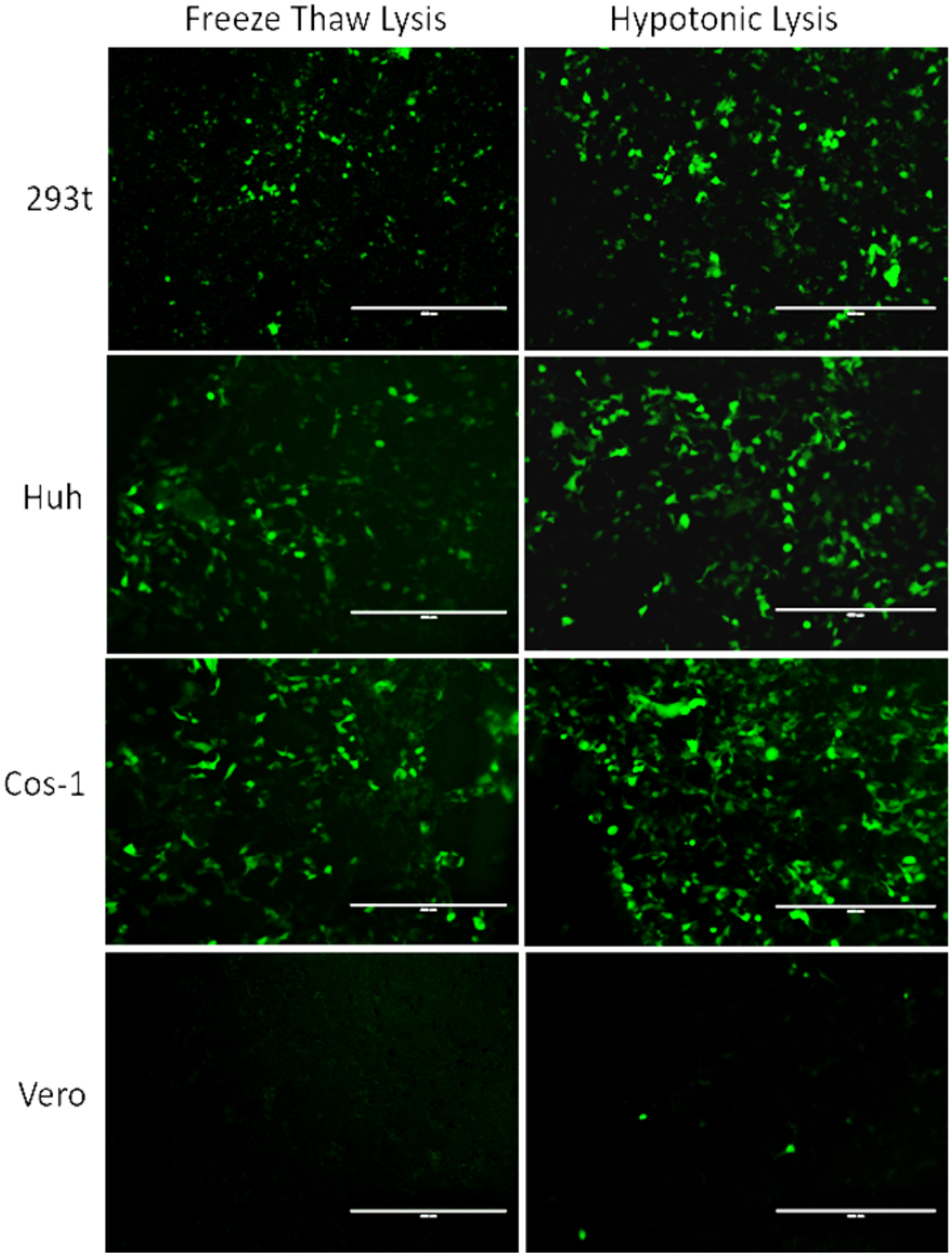
In vitro transduction of human and nonhuman primate cell lines by rAAV6 recovered using freeze–thaw and water-based hypotonic lysis. Representative fluorescence micrographs showing GFP expression in HEK293T, Huh7.5, COS-1, and Vero cells at 72 h post-transduction with rAAV6 preparations obtained using freeze–thaw (FT, left column) or water-based hypotonic (WH, right column) lysis. Scale bars, 400 μm.

An important consideration when evaluating alternative cell lysis methods is the potential for increased contamination with host cell proteins (Leibiger et al., 2025).

Coomassie staining revealed broadly similar electrophoretic profiles between WH- and FT-derived rAAV6 preparations, with VP1, VP2, and VP3 constituting the predominant detectable protein bands (Figure 3). Although additional faint bands were more apparent in the WH-derived preparation, no additional prominent protein bands were observed. The qualitative nature and limited sensitivity of Coomassie staining, however, preclude definitive conclusions regarding differences in protein purity or the abundance of low-level contaminants.

rAAV6 preparations recovered using either method mediated GFP expression in HEK293T, Huh7.5, and COS-1 cells (Figure 4), demonstrating that WH-derived vectors retained biological activity. Interestingly, GFP expression appeared more widespread in cells transduced with WH-derived preparations, particularly in Huh7.5 and COS-1 cells. Minimal GFP expression was observed in Vero cells with either preparation, suggesting that recipient-cell characteristics may contribute to differences in transgene expression (Martinez et al., 2025; Zengel et al., 2025).

One possible explanation for the observed differences in GFP expression is rAAV particles’ susceptibility to freeze–thaw-associated stress. Howard and Harvey reported reduced AAV1-mediated transgene expression after repeated freeze–thaw cycles, whereas Thomas et al. demonstrated formulation-dependent changes in AAV6.2FF infectivity and particle stability (Howard and Harvey, 2017; Thomas et al., 2024). Xu et al. provided a potential molecular explanation by demonstrating freeze–thaw-associated leakage of encapsidated single-stranded vector DNA across multiple AAV serotypes (Xu et al., 2022). Although these studies primarily examined formulated vector preparations, their findings suggest that freeze–thaw-associated changes in vector integrity may contribute to the differences observed in the present study. Nevertheless, because we did not directly assess encapsidated genome integrity and evaluated transgene expression qualitatively, this interpretation remains speculative.

To examine the broader applicability of WH, we extended our comparative analysis to six additional AAV capsid types carrying a common CMV-GFP reporter cassette (Figure 5). The magnitude and direction of differences in vector genome concentrations between WH and FT varied among capsid types. None of the individual comparisons reached statistical significance following correction for multiple testing. Although these findings support the feasibility of WH across multiple capsid types, the limited sample size and variability among independent experiments preclude definitive conclusions regarding equivalence between the two recovery methods.

A practical advantage of WH is that it eliminates repeated freeze–thaw cycles without introducing chemical detergents. Detergent-based lysis may introduce residual surfactants that require clearance and monitoring during downstream purification (Islam et al., 2025; Ming et al., 2025). Furthermore, regulatory restrictions on certain nonionic surfactants, including Triton X-100, under the European Union’s Registration, Evaluation, Authorization and Restriction of Chemicals (REACH) regulation have increased interest in alternative approaches to cell disruption (European Commission, 2017; Ming et al., 2025). The simplicity of WH and its potential to reduce processing time and sample handling may be particularly advantageous for academic vector core facilities and research laboratories routinely processing multiple independent vector preparations.

Several limitations warrant consideration. Because cell-associated and extracellular vector fractions were combined before purification, we could not independently determine the relative contribution of intracellular vector release to the measured genome concentrations. Furthermore, vector genome concentrations do not directly establish total recovery yield, which also depends on the final preparation volume. Differences in sample processing between the two workflows limit how much of the observed variation can be attributed to the lysis method. Biochemical and functional characterization was primarily qualitative and restricted to rAAV6. The economic benefits and scalability of WH also remain to be established.

In conclusion, water-based hypotonic lysis represents a simple, detergent-free approach to laboratory-scale rAAV recovery. Its applicability across multiple capsid types, together with the retention of rAAV6-mediated transgene expression, supports its potential utility in research laboratories and academic viral vector core facilities. The elimination of repeated freeze–thaw cycles and the potential to simplify downstream processing warrant further evaluation of this approach for large-scale rAAV manufacturing.

## Author contributions

R.S.: Investigation, methodology, data acquisition, and original draft writing. A.S.: Investigation, data acquisition, and validation. S.P.: Conceptualization, methodology, supervision, project administration, formal analysis, funding acquisition, and manuscript preparation, review, and editing. All authors reviewed and approved the final manuscript.

## Funding

This work was supported in part by the National Institutes of Health (NIH) under award number R21AI151475 to S.P. and by institutional resources provided by the Viral Vector Core, University of South Carolina Floyd School of Medicine.

## Declaration of competing interests

Sujit Pujhari and Ronald Smithwick are named inventors on a provisional patent application filed by the University of South Carolina covering the water-based hypotonic lysis method described in this manuscript. The authors declare no other competing interests.

## Notes

### Competing Interest Statement

The authors have declared no competing interest.

